# The Muscle Cuff Regenerative Peripheral Nerve Interface Remains Viable for Long-Term Biological Amplification of Peripheral Nerve Signals

**DOI:** 10.64898/2026.12.27.775904

**Authors:** Yucheng Tian, Aref Rastegar, Che-Hsiung Lee, Melanie J. Wang, Widya Adidharma, Katherine L. Burke, Rithvik Kodali, Alison K. Snyder-Warwick, R. Brent Gillespie, Paul S. Cederna, Stephen W.P. Kemp

## Abstract

Restoring motor control in individuals with musculoskeletal disorders remains a critical challenge, with exoskeletons offering a promising avenue for functional assistance. However, current exoskeleton control interfaces are limited by instability and unreliable quality of the detected motor control signals. To address this limitation, the Muscle Cuff Regenerative Peripheral Nerve Interface (MC-RPNI) was recently developed as a novel biological and surgical solution designed to amplify efferent motor signals from intact peripheral nerves, thereby improving detectable motor signals, signal decoding, and ultimately exoskeleton control. While prior in situ MC-RPNI studies have demonstrated successful signal amplification at 3 months postoperatively in a rat model, the long-term viability and functionality of the MC-RPNI remain unknown. In this study, we evaluated the MC-RPNI over a 12-month period by assessing its structural integrity and functional performance. This maturation period represents a substantial proportion of the rat’s lifespan and therefore a chronic assessment in the context of biological aging. Macroscopically, the 12-month MC-RPNIs appeared healthy and viable with excellent vascularity. Histological analysis demonstrated sustained muscle reinnervation, indicating robust long-term biological integration. Electrophysiological recordings conducted in situ confirmed persistent, high-amplitude evoked compound muscle action potentials (4.08 ± 1.41 mV). The MC-RPNI amplified nerve signals by 120 times at 12 months after MC-RPNI surgery. These findings support the long-term viability of the MC-RPNI for neural signal amplification well beyond the previously studied 3-month maturation. This highlights the translational potential of the MC-RPNI as a chronically viable biological interface to acquire motor signals from intact nerves for advanced exoskeleton control.

## 1. Introduction

According to the World Health Organization (WHO), over 1.7 billion people worldwide live with musculoskeletal conditions that limit their mobility, independence, and overall quality of life (Cieza et al., 2021; World Health Organization, 2022). This pressing burden underscores the need for effective solutions to restore lost motor function (Briggs et al., 2018). In the past decade, exoskeletons, which are robotic devices designed to assist individuals with severe motor impairments (e.g., stroke (Takahashi et al., 2015; Awad et al., 2017), spinal cord injury (Louie et al., 2015; Gil-Agudo et al., 2023), multiple sclerosis (Kozlowski et al., 2017), brachial plexus injury (Xu et al., 2020), and amyotrophic lateral sclerosis (Proietti et al., 2023)) by interpreting and acting on their movement intent, have emerged as a promising neurotechnology (Dollar and Herr, 2008; Louie et al., 2015; Takahashi et al., 2015; Awad et al., 2017; Kozlowski et al., 2017; Zhang et al., 2017; Gil-Agudo et al., 2023; Proietti et al., 2023). Despite substantial advances in exoskeleton design and control algorithms, the widespread clinical adoption of exoskeleton technology remains limited. A major barrier is the ability to obtain stable, high-quality biological signals that reflect users’ movement intent reliably over extended periods. Exoskeletons function by detecting neural motor intent signals (e.g., arm extension, knee flexion), translating those motor signals into movement commands, and then activating the robotic device to execute the intended motion, thereby bypassing impaired musculoskeletal signal transduction pathways (Lyu et al., 2019; Colucci et al., 2022). Traditionally, surface electromyography (sEMG) has been used to capture these signals (Lyu et al., 2019; Trigili et al., 2019; Sul et al., 2025; Zhao et al., 2025). Several research groups have also explored brain recordings (Bhagat et al., 2016; Donati et al., 2016; Al-Quraishi et al., 2018; Benabid et al., 2019), including electroencephalography, or EEG, and electrocorticography, or ECoG. However, these methods often suffer from low-amplitude efferent motor action potentials, low signal-to-noise ratios (SNRs), and unreliable recordings arising from signal attenuation due to electrode dislocation and limited signal specificity (Gao et al., 2022; Sul et al., 2025). These limitations have hindered the clinical translation of even the most advanced, lightweight, and adaptive exoskeletons.

To address limitations in peripheral motor signal acquisition, the Muscle Cuff Regenerative Peripheral Nerve Interface (MC-RPNI) was recently developed as a biological interface for improving the quality and robustness of motor control signals through surgical reconstruction (Kubiak et al., 2021). In MC-RPNI surgery, a free denervated, devascularized skeletal muscle graft is circumferentially wrapped around an intact peripheral nerve (Fig. 1) (Kubiak et al., 2021; Svientek et al., 2022; Berberoglu et al., 2024). Over a 3-month maturation period, axons from the peripheral nerve sprout into the denervated muscle graft through the created epineurial window on the nerve and form functional neuromuscular junctions (NMJs) to reinnervate the muscle graft. The efferent motor action potentials from peripheral nerves are typically detected on the microvolt scale, whereas activation of muscle produces signals in the millivolt range (Fig. 1) (Kubiak et al., 2021; Svientek et al., 2022; Barkhaus et al., 2024; Berberoglu et al., 2024; Shu et al., 2024; Tian et al., 2024). As a result, the MC-RPNI functions as a biological amplifier of peripheral motor signals: muscle naturally amplifies small neural inputs from nerves into large electrical signals through muscle fiber contraction (Barkhaus et al., 2024). Kubiak et al. (2021) previously reported 10-20x signal amplification through MC-RPNIs in anesthetized rats, demonstrating compelling evidence of biological amplification of efferent motor action potentials (Kubiak et al., 2021). Notably, the MC-RPNI also mitigates signal degradation over time related to foreign-body reactions as seen in non-biologic peripheral nerve interfaces (Tian et al., 2025) and produces clean, high-amplitude motor signals, making it a potential long-term interface for precise exoskeleton control. However, prior MC-RPNI *in situ* studies evaluated only the initial electrophysiological and histological outcomes in rats at 3 months postoperatively (Kubiak et al., 2021; Svientek et al., 2022). The chronic viability and longevity of the MC-RPNI remain unknown.

**Figure 1.**
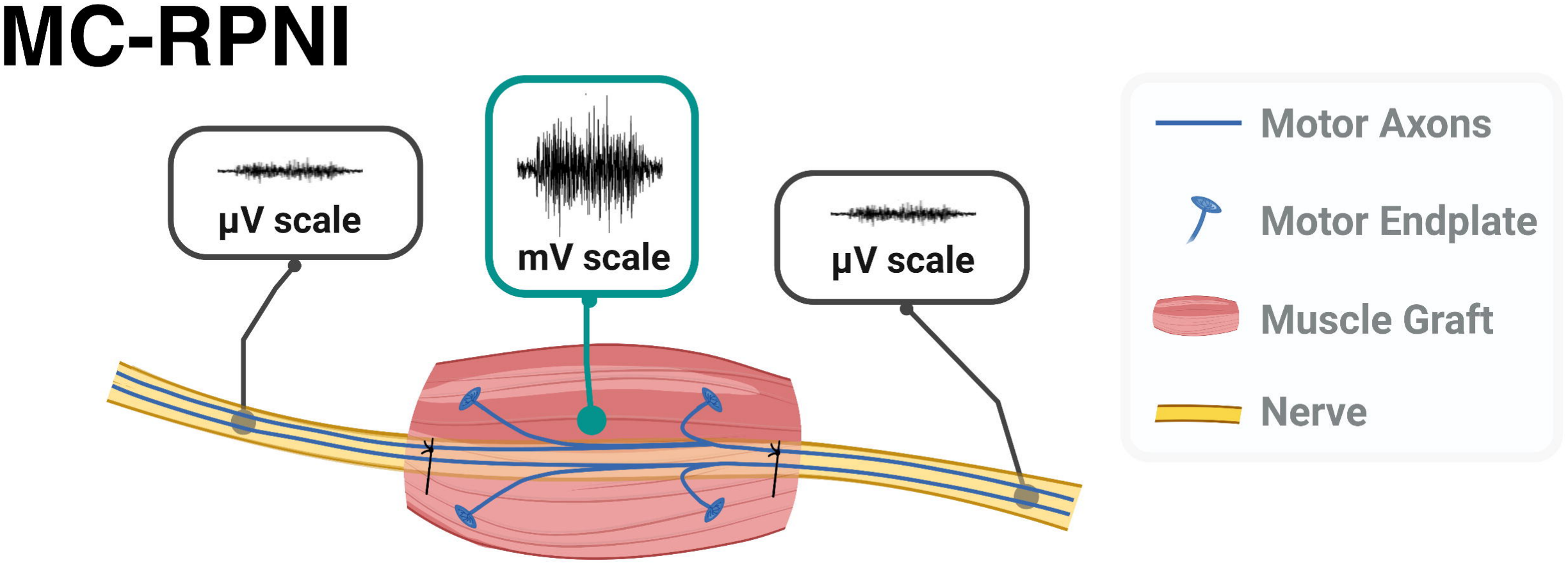
Diagram of an MC-RPNI interface for exoskeleton control. MC-RPNI serves as a bio-amplifier to provide improved motor signals.

In this study, we investigated the longevity of the MC-RPNI in a rat model by assessing its structural integrity, reinnervation, and electrophysiological function at 3 months (current maximum duration in the literature (Kubiak et al., 2021; Svientek et al., 2022)) and 12 months (chronic assessment) postoperatively. The surgical model was created on the common peroneal (CP) nerve with a muscle graft from a donor rat of the same strain. Surgical observation of the muscle graft and histological analysis confirmed that the MC-RPNIs were healthy, reinnervated, and revascularized after 12 months of maturation, which corresponds to approximately 30 years in humans, based on age-equivalency estimates (Sengupta, 2013). Electrophysiological data demonstrated that high-amplitude signals from 12-month MC-RPNIs could be detected reliably *in situ*, despite expected natural age-related degradation of muscle tissue. These findings confirm that the MC-RPNI is a chronically viable biological interface for exoskeleton control, extending its translational potential beyond short-term proof-of-concept studies toward long-term clinical applications.

## 2. Methods

### 2.1 Surgical procedure

Twelve male Fischer rats aged 2 months, with an average body weight of 244.2 ± 17.4 g, were randomly assigned to two experimental groups: (1) a 3-month MC-RPNI maturation period (n = 6); and (2) a 12-month MC-RPNI maturation period (n = 6). Animals from different groups were housed in separate cages. All surgical procedures were approved by and conducted in compliance with the University of Michigan Institutional Animal Care and Use Committee (IACUC) guidelines. All surgeries and electrophysiology procedures were performed under aseptic conditions with general inhalational anesthesia (Vetamac), consisting of 2% isoflurane in 98% oxygen. A heating pad was placed beneath each animal to maintain normothermia throughout the procedure. Analgesics (carprofen-saline mixture) were administered perioperatively and postoperatively for pain management.

To create the MC-RPNI, the left thigh was shaved and prepared using alternating applications of iodine and alcohol wipes. A linear incision was made along the lateral thigh, and blunt dissection of the biceps femoris exposed the sciatic nerve. The CP nerve was identified at the trifurcation of the sciatic nerve approximately at the mid-portion of the thigh. A 10 mm longitudinal epineurial window was then created over the CP nerve by removing the epineurium from approximately 15-20% of the circumference of the nerve, without damaging the nerve. Next, a donor rat extensor digitorum longus (EDL) muscle was harvested and trimmed to 10 mm in length, preserving the thicker central portion of the muscle. Subsequently, a longitudinal groove was created deep within the EDL muscle graft, and the CP nerve was gently positioned within the groove approximately 5 mm distal to the sciatic trifurcation. The epineurial edges on both sides of the epineurial window were secured to the muscle graft with 9-0 Ethilon sutures to anchor the nerve to the graft. The muscle graft was then wrapped circumferentially around the nerve and sewn to itself using 8-0 Ethilon in 4-5 sutures in a simple interrupted fashion to create the MC-RPNI construct (Fig. 1). Finally, the surgical incision in the thigh area was closed by reapproximating the biceps femoris and fascia in a bilayer fashion. The MC-RPNI constructs were allowed to regenerate, revascularize, and reinnervate over their respective time frames of 3 and 12 months of maturation.

### 2.2 Electrophysiology

For electrophysiological measurements, rats were anesthetized under general inhalational anesthesia. The CP nerve and the MC-RPNI were surgically re-exposed through the previous incision at 3 or 12 months postoperatively. To evaluate the biological amplification of peripheral nerve signals by the MC-RPNI, a nerve hook electrode was placed on the sciatic nerve proximal to the sciatic trifurcation for electrical stimulation. A recording nerve cuff electrode (MicroProbes., Gaithersburg, MD, USA) was placed around the CP nerve proximal to the MC-RPNI and bipolar intramuscular electrodes (Chalgren Enterprises, Inc., Gilroy, CA, USA) were implanted into the MC-RPNI. To minimize muscle crosstalk and noise from unexpected electrical activation and mechanotransduction, the tibial and sural nerves were transected distal to the sciatic trifurcation. Biphasic electrical stimulation was delivered to the sciatic nerve and the evoked compound nerve action potentials (CNAPs) from the CP nerve and the evoked compound muscle action potentials (CMAPs) from the MC-RPNI were recorded (Natus Medical Inc., Middleton, WI, USA). The signal amplification factor was calculated as the ratio of the peak-to-peak CMAP amplitude from the MC-RPNI to the peak-to-peak CNAP amplitude from the CP nerve and a paired t-test was used to compare the amplitudes, with statistical significance defined as p < 0.05. To evaluate the preservation of distal muscle function following MC-RPNI surgery, a new linear incision was made along the ipsilateral anteroposterior aspect of the leg to identify the distal EDL muscle. A latex barrier was inserted between the lower two-thirds of the EDL and adjacent muscles to isolate the recording field. A nerve cuff electrode (MicroProbes., Gaithersburg, MD, USA) was placed around the CP nerve proximal to the MC-RPNI for electrical stimulation. Bipolar intramuscular electrodes (Chalgren Enterprises, Inc., Gilroy, CA, USA) were implanted into both the MC-RPNI and the distal EDL muscle for recording. Biphasic electrical stimulation was delivered to the proximal CP nerve and the evoked peak-to-peak CMAPs from both the MC-RPNI and EDL were recorded simultaneously (Natus Medical Inc., Middleton, WI, USA). For both experimental setups, a ground electrode was positioned at the base of the rat’s tail by inserting a unipolar needle electrode into the subcutaneous tissue. The hindlimb was secured at the knee and ankle joints to reduce motion artifact. Body temperature mineral oil was applied to the recording site to maintain tissue moisture, improve electrical insulation, and preserve thermal stability during recording. Electrode impedance within the tissue was verified prior to each recording session (Natus Medical Inc., Middleton, WI, USA) and consistently measured below 5 kΩ throughout the experiment. To determine maximum CMAP amplitude, the sciatic nerve or proximal CP nerve was stimulated with incrementally increasing current amplitudes until a plateau in CMAP peak-to-peak amplitude was achieved, while the 1 Hz stimulation frequency and 0.05 ms pulse width were kept constant. Recorded CMAPs were bandpass filtered between 100 Hz and 3000 Hz, and a notch filter was applied to suppress line noise. All recordings were performed in a shielded electrophysiology rig to limit external interference. Maximum CMAP amplitudes for 3-month and 12-month MC-RPNIs were reported as mean ± standard error of the mean (SEM).

### 2.3 Histology

Following surgical exposure and electrophysiological testing at either the 3-month or 12-month endpoint, the MC-RPNI and both the ipsilateral and contralateral EDL muscles were harvested. Animals were then euthanized in accordance with IACUC protocols. Muscle tissues were embedded in optimal cutting temperature (OCT) compound and cryosectioned at a thickness of 20 µm. To assess muscle morphology, cryosectioned 3-month and 12-month MC-RPNI and EDL samples (cut perpendicular to muscle fibers) were stained with hematoxylin and eosin (H&E) to visualize muscle fibers, connective tissue, nuclei, and overall tissue architecture. Additional cryosectioned 3-month and 12-month MC-RPNI samples (cut parallel to muscle fibers) were stained using immunohistochemical (IHC) markers: neurofilament 200 (NF 200, 1:500 dilution) to label axons and alpha-bungarotoxin (α-BTX, 1:100 dilution) to label motor endplates and identify NMJs. The presence of intact NMJs was used as an indicator of sustained reinnervation of muscle fibers (Rodríguez Cruz et al., 2020). All H&E and IHC-stained samples were imaged using a Nikon confocal microscope at 10x and 60x magnification, respectively. Additionally, the centralized nuclei in muscle fibers from the H&E samples were imaged at 40x magnification using the same confocal microscope. The presence of centralized nuclei was used as an indicator of muscle regeneration (Meyer, 2018).

## 3. Results

### 3.1 MC-RPNI structural integrity

All rats in both the 3-month and 12-month groups remained free of complications during the experimental timeline. Throughout the study, all animals remained ambulatory, in good health, and showed no signs of distress or pain. In all rats across both groups, the MC-RPNIs appeared healthy and viable with excellent vascularity, indicating sustained tissue viability at both short-term (3 months) and long-term (12 months) follow-up (Fig. 2). The MC-RPNI muscle grafts, each originally 10 mm in length, showed no sign of atrophy in either group.

**Figure 2.**
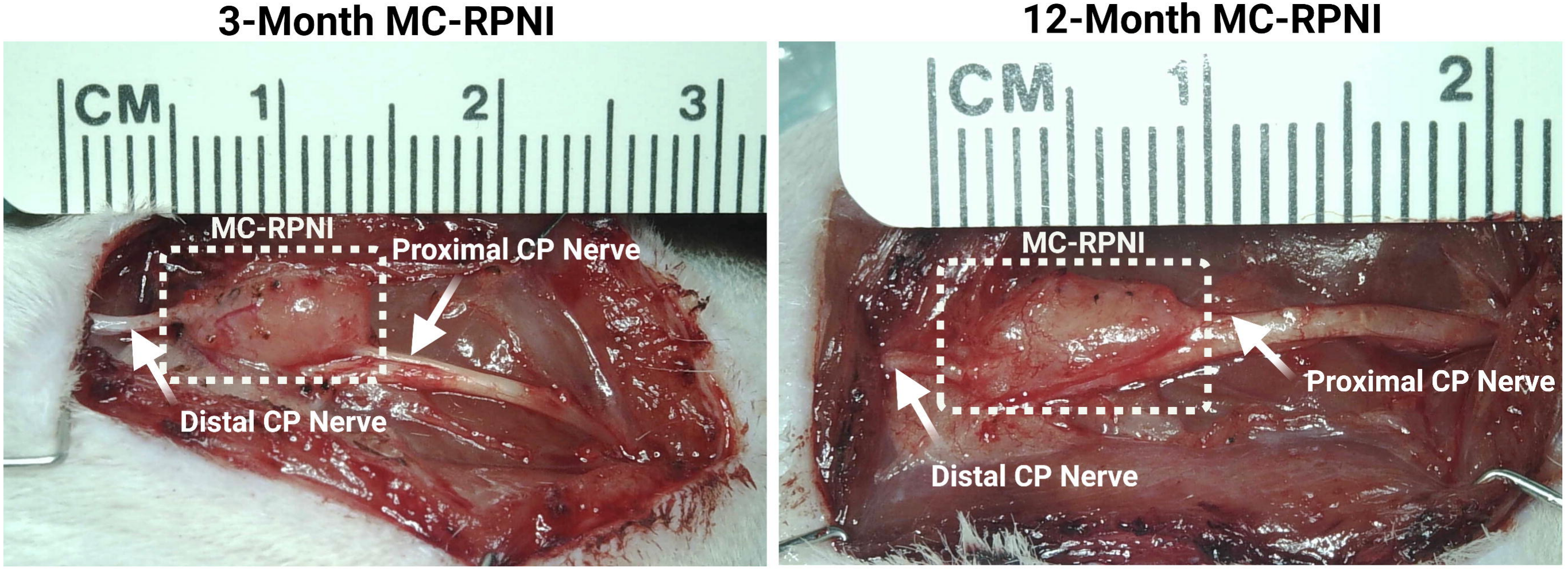
Gross morphology of the MC-RPNI after 3 months (left) and 12 months (right) of maturation. The MC-RPNI construct and the CP nerve 3 months and 12 months after surgery both maintained a healthy appearance, with preserved tissue integrity and vasculature through surgical observation.

Histological analysis using H&E staining revealed that the MC-RPNIs preserved healthy muscle architecture at both timepoints (Fig. 3A). Increased interstitial connective tissue and regions of apparent adipose tissue were observed in 12-month MC-RPNIs, which was consistent with expected age-related physiologic changes and did not reflect pathological degeneration. Individual muscle fibers in 12-month MC-RPNIs remained well organized, clearly distinguishable, and exhibited morphology comparable to naive contralateral EDL muscle (Fig. 3A).

**Figure 3.**
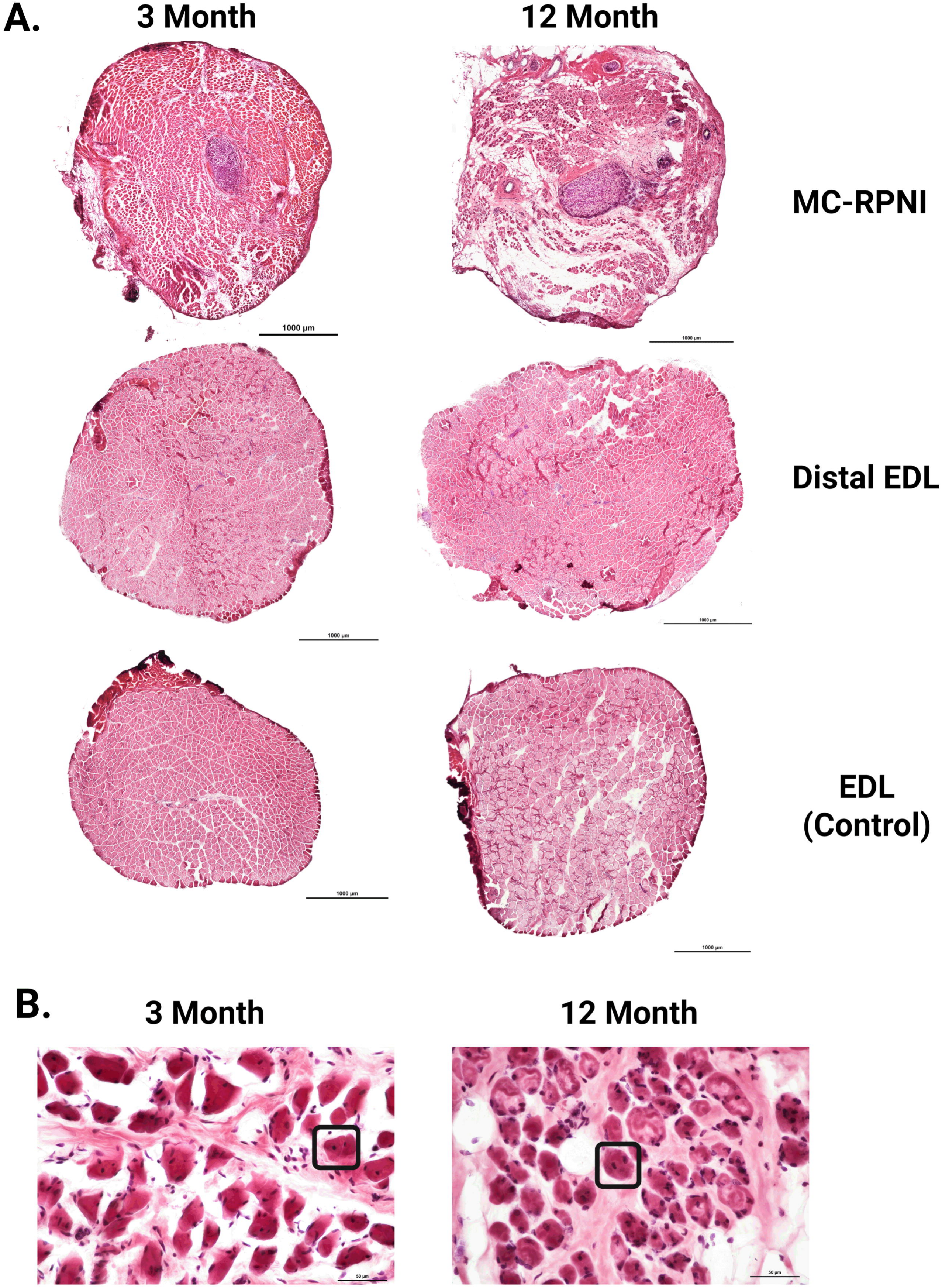
H&E staining illustrating (A) muscle morphology of the MC-RPNI, EDL muscle distal to the MC-RPNI, and the contralateral EDL (control) in both 3-month and 12-month groups. Scale bar: 1000 µm. (B) The presence of centralized nuclei in the 3-month and 12-month MC-RPNI muscle fibers indicates muscle regeneration. Examples are marked with black boxes. Scale bar: 50 µm.

### 3.2 MC-RPNI regeneration and reinnervation

H&E-stained sections revealed centralized nuclei within muscle fibers in both 3-month and 12-month MC-RPNIs, a hallmark feature of muscle regeneration, confirming that the constructs underwent regeneration following denervation from muscle harvest (Fig. 3B). In addition, IHC staining confirmed the presence of intact NMJs within the MC-RPNIs (Fig. 4). Microscopic images taken across multiple tissue depths illustrated the axonal projections from the CP nerve (NF 200) connecting to motor endplates within the MC-RPNI (α-BTX), indicating that muscle reinnervation was not localized but rather occurred across multiple regions and tissue depths in both 3-month and 12-month MC-RPNIs with visible axon branches (Fig. 4). These histological findings were consistently observed in all rats across both maturation timepoints. The presence of intact NMJs is an important marker for muscle reinnervation as NMJs are critical for initiating muscle contractions and therefore for providing robust electrical signals of the muscle.

**Figure 4.**
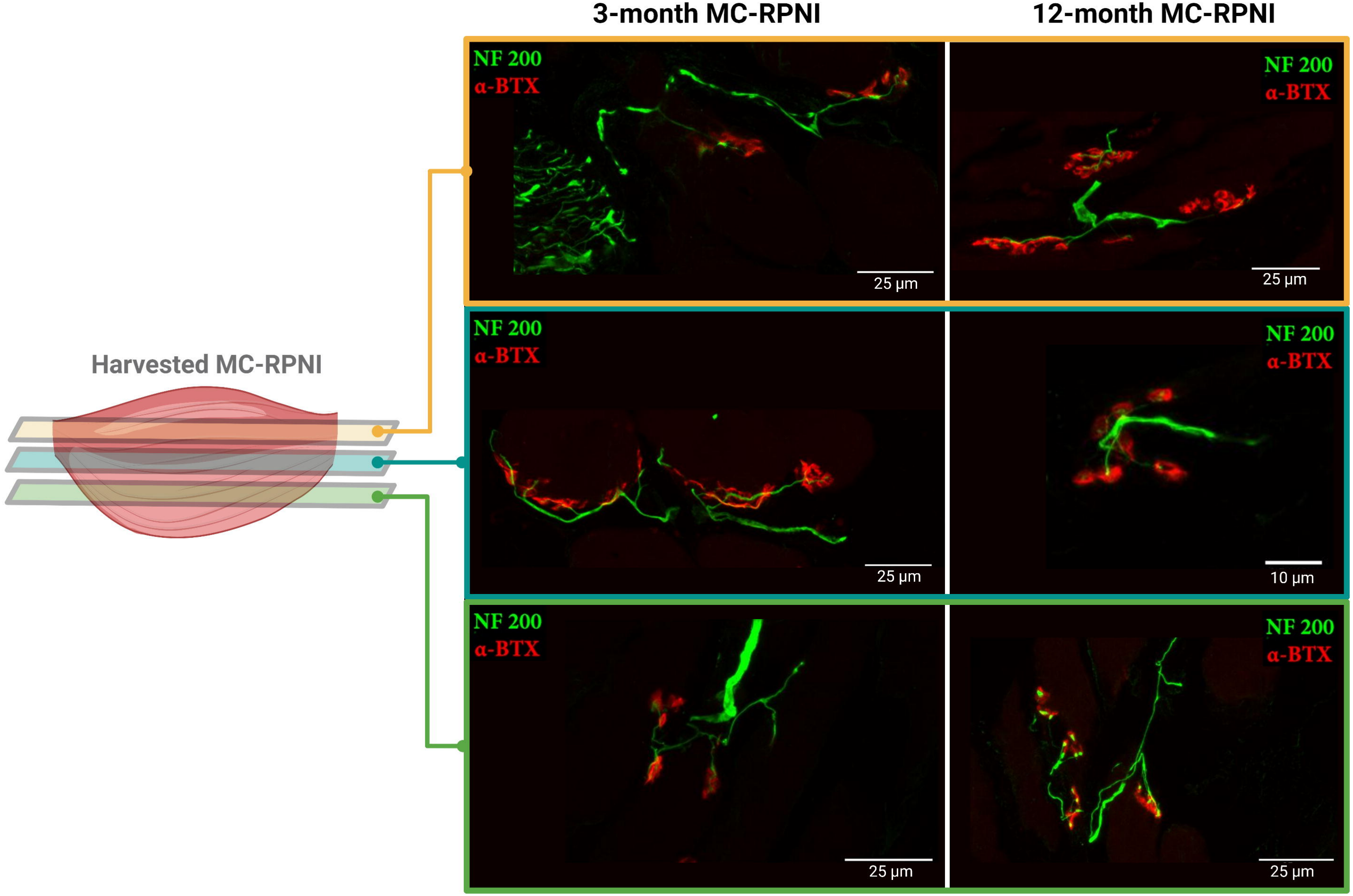
IHC staining illustrating reinnervation of the 3-month and 12-month MC-RPNI with the formation of intact neuromuscular junctions across multiple depths of the MC-RPNI.

### 3.3 MC-RPNI electrophysiology

In 12-month MC-RPNIs, using the experimental setup illustrated in Figure 5A, CMAP amplitudes at 12 months remained robust on the mV scale and were substantially higher than µV-level recordings from the CP nerve (p < 0.0001) (Fig. 5B). The average maximum CMAP amplitude was 4.08 **±** 1.41 mV in 12-month MC-RPNIs and the average amplification factor of peak-to-peak MC-RPNI signal to CP nerve signal was 120-fold among all animals (Fig. 5B). Furthermore, electrical stimulation of the proximal CP nerve consistently induced visible contraction of the MC-RPNI construct as well as the distal EDL muscle (Fig. 5C), which further demonstrates reinnervation of the MC-RPNI. Importantly, CMAP signals recorded *in situ* from 12-month MC-RPNIs in all animals (n=6) exhibited consistent waveforms, with signal shape, duration, and amplitude aligning with prior electrophysiological findings (Fig. 5D) (Kubiak et al., 2021; Svientek et al., 2022). The average maximum CMAP amplitude was 7.91 **±** 1.05 mV in 3-month MC-RPNIs with an average amplification factor of 156 among all animals. These results demonstrate that MC-RPNIs retain reliable signal amplification capability even after extended maturation, supporting their potential utility as a long-term motor control interface.

**Figure 5.**
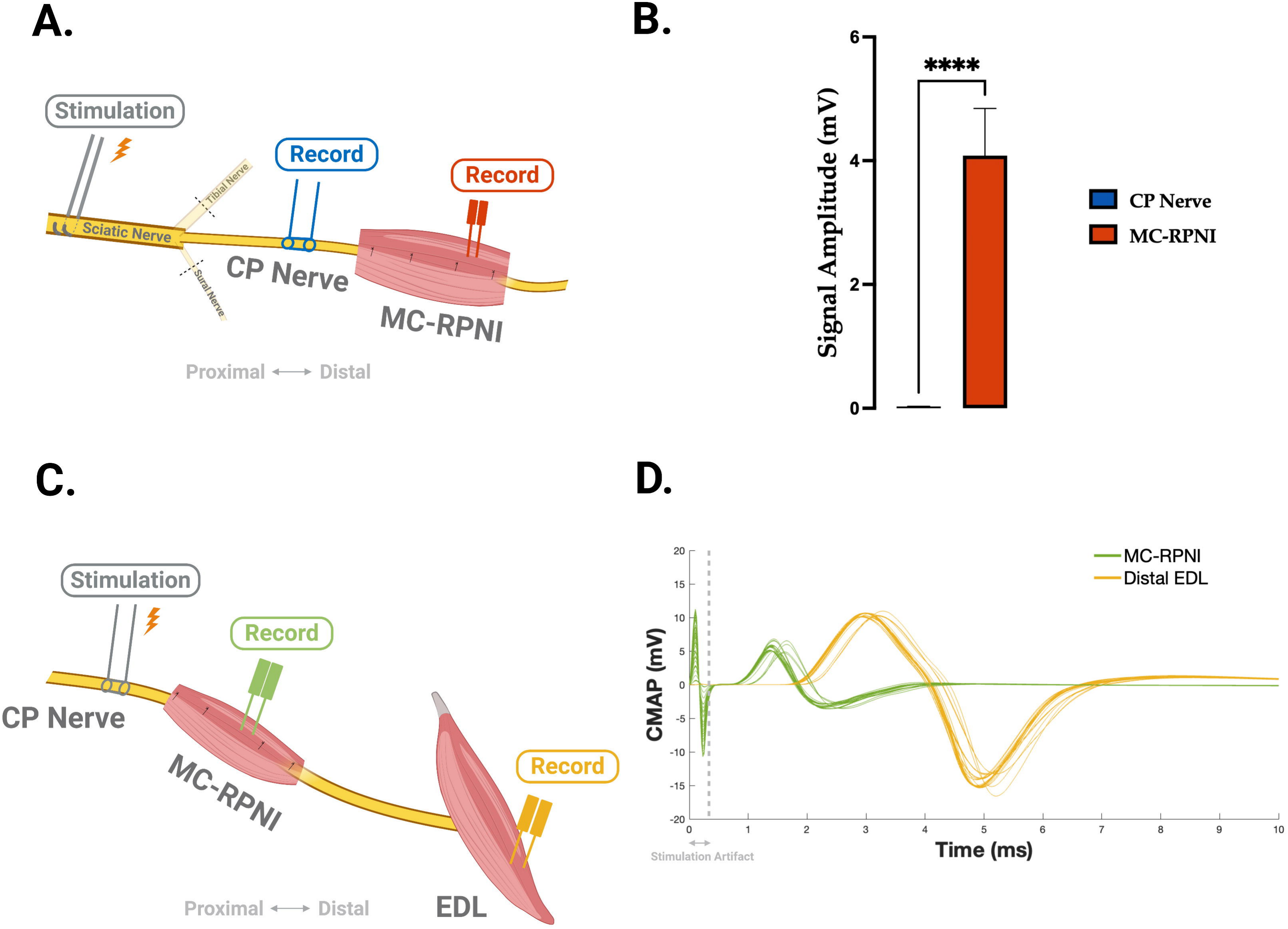
Electrophysiological testing 12 months after the MC-RPNI surgery demonstrated the biological amplification of neural signals by the MC-RPNI and preservation of distal muscle function in the long term. (A) Experimental setup. CNAPs were recorded from the CP nerve and CMAPs were recorded from the MC-RPNI following electrical stimulation of the sciatic nerve. (B) Signal amplitude of the MC-RPNI was significantly higher than that of the CP nerve (p < 0.0001). The average amplification factor was 120-fold among all animals. (C) Experimental setup. CMAPs were recorded from both the MC-RPNI and distal EDL muscle following electrical stimulation of the proximal CP nerve. (D) Representative CMAP waveforms for 12-month MC-RPNI, as well as simultaneous distal EDL recordings exhibiting distinct latencies related to the anatomical location of the muscle.

### 3.4 Distal muscle function of the CP nerve

In both experimental groups, the EDL muscle distal to the MC-RPNI—which is also innervated by the CP nerve—as well as the contralateral EDL muscle (control) displayed well-preserved muscle fiber organization, with no histological evidence of denervation, atrophy, or fibrosis (Fig. 3A). These observations suggest that the MC-RPNI surgery did not compromise distal muscle health or function, regardless of the length of the maturation period. Previously, Kubiak et al. (2021) reported that distal EDL muscle function was not impaired 3 months postoperatively, based on the muscle’s maintained ability to generate evoked electrical activity following MC-RPNI surgery (Kubiak et al., 2021). However, in that work, electrophysiologic measurements were collected at separate time points rather than simultaneously. In this study, we simultaneously recorded both MC-RPNI and distal EDL activity at 12 months postoperatively, confirming that both MC-RPNI (reinnervated muscle) and EDL (naïve muscle) can independently contract and produce high-amplitude CMAPs with distinct signal amplitudes and latencies, and that distal muscle motor function is preserved following MC-RPNI surgery (Fig. 5D). These findings demonstrate that electrophysiologic independence and high signal quality are preserved long-term (Fig. 5B, 5D).

## 4. Discussion

The growing demand for assistive exoskeletons highlights the urgent need to restore motor function and improve independence and quality of life for individuals with motor impairments. A critical component of effective and intuitive exoskeleton control is a neural interface that detects and decodes the user’s intended motion. However, current control systems are limited by low SNRs and poor long-term interface stability. The MC-RPNI offers a biologically inspired solution that overcomes these limitations by leveraging the body’s natural regenerative capacity. Unlike traditional interfaces, which often struggle with precise electrode placement and signal processing, MC-RPNIs leverage the muscle’s ability to regenerate and reinnervate, and to subsequently amplify small peripheral nerve signals from the microvolt scale to the millivolt scale. This biological amplification is made possible by regenerating axons sprouting from the nerve and forming NMJs, allowing the reinnervated muscle to contract upon receiving motor commands from the nerve. Moreover, interfacing with the reinnervated muscle to detect motor control signals provides greater surface area and biological stability for electrode placement (either epimysial or intramuscular) compared to direct nerve interfaces. Additionally, the proximity of the implanted interface to the target tissue enhances signal specificity and reduces noise, making the MC-RPNI a promising exoskeleton motor control interface.

The MC-RPNI surgery originally described in the manuscript by Svientek et al. is straightforward, reproducible, and requires minimal microsurgical skills (Svientek et al., 2022). Kubiak et al. demonstrated the physiologic signaling of the MC-RPNI in rats *in situ* 3 months after the surgery in which the construct was created, validating the signal amplification (10-20x), tissue integrity, and uncompromised distal muscle function (Kubiak et al., 2021). A 3-month post-operative period for muscle regeneration and reinnervation has been commonly used as an established endpoint for maturation, electrophysiological assessment, and tissue analysis (Frost et al., 2018; Svientek et al., 2020; Hu et al., 2021; Burke et al., 2022). Therefore, only experimental outcomes 3 months postoperatively were previously evaluated.

This study addresses a critical gap in the literature by evaluating the long-term viability of the MC-RPNI beyond the established 3-month window in a rat model. Long-term functionality is essential for clinical translation, particularly to assess: (1) the sustained health of the MC-RPNI construct; (2) the duration of sufficient signal quality for advanced exoskeleton control long-term; and (3) the long-term effects on the distal muscle. Using an uninjured rat model, we demonstrated that the MC-RPNI remained structurally intact and functionally active 12 months postoperatively. This is a significant advancement, as 12 months represents a substantial portion of the rat’s lifespan (typically 2-3 years for Fischer rats), approximately equivalent to 30 years in humans. This study demonstrates preserved, healthy muscle architecture, despite aging, and evidence of NMJ formation and sustained muscle reinnervation 12 months postoperatively. Furthermore, the 12-month MC-RPNIs continued to produce high-amplitude CMAPs on the millivolt scale, in contrast to microvolt-level signals typically seen in nerve recordings. Importantly, distal muscle function was preserved structurally and electrophysiologically following the MC-RPNI surgery performed more proximally along the nerve. These findings mark an important milestone toward the development of reliable, long-term neural interfaces for motor restoration. Chronic interfaces need to be reliable for years in humans, and the chronic viability of the MC-RPNI demonstrated in this study paves the way for the real-world, long-term implementation of exoskeletons in patients with motor impairments.

We recognize that 3-month and 12-month MC-RPNIs were created by two different surgeons, which introduces surgeon-specific variability and limits the validity of a direct statistical comparison. As a result, statistical comparisons between 3-month and 12-month MC-RPNIs were not conducted. Due to surgeon variability, observed differences between the two timepoints cannot be attributed specifically to changes in MC-RPNI performance.

While the results of this study are promising, several critical steps are still needed before clinical translation. First, further *in vivo* studies are necessary to evaluate real-time, volitional motor signals generated by the MC-RPNI. Current data were collected *in situ* from rats under anesthesia, with evoked muscle responses (i.e., CMAPs) rather than spontaneous motor activity (i.e., EMGs). Future studies should demonstrate functional signal amplification during locomotion in freely moving animals. Second, the long-term viability of chronically implanted electrodes must be thoroughly investigated. Although the MC-RPNI construct remains chronically viable, the interface will fail in practice if the implanted electronics cannot integrate stably with tissue over time. Tissue damage, fibrosis, and potential electrode displacement can all contribute to the degradation of motor signal quality over time (Streit et al., 2012; Quinn et al., 2024; Ban et al., 2026). Importantly, our prior clinical RPNI (muscle graft on a transected nerve) studies in individuals with upper limb amputations (Vu et al., 2020) have demonstrated stable motor signal recordings using chronically implanted electrodes over extended periods (Vu et al., 2023). These findings suggest that chronic electrode integration with the MC-RPNI (muscle graft on an intact nerve) may also be feasible; however, this remains to be directly evaluated. Third, the current study and prior work have focused on MC-RPNIs created on the CP nerve in the rat hindlimb for validation, which have provided a preclinical foundation for functional restoration approaches such as exoskeleton-assisted restoration of foot dorsiflexion in individuals with foot drop for instance. Expanding this surgical approach to other peripheral nerves will be essential to establish the generalizability of biological amplification. We expect that MC-RPNI will function as a bio-amplifier on peripheral nerves that maintain regenerative capacity; however, this remains to be thoroughly demonstrated. Fourth, the dimensions and location of the MC-RPNI should also be investigated. The relationship between the available neural input and muscle graft size may influence the extent of muscle reinnervation and, consequently, the resulting neural signal amplification. Although the present study demonstrates sustained reinnervation and electrophysiological function at 12 months, the optimal nerve-to-muscle innervation ratio was not directly evaluated. Similar to the RPNI study by Hu et al (Hu et al., 2021)., future studies should determine whether muscle graft dimensions should be optimized according to nerve size to achieve long-term, robust motor signal transduction in the MC-RPNI. Importantly, MC-RPNIs in this study were created on the healthy, uninjured CP nerve as a proof-of-concept. Future preclinical studies should also determine the optimal placement of the MC-RPNI relative to the site of nerve injury. Placement proximal to the injury may be advantageous because the proximal nerve remains connected to the intact motor pathways capable of conveying efferent motor commands. Lastly, a rat-scale exoskeleton actuated by MC-RPNI signals recorded *in vivo* has been developed (Kuperus et al., 2025; Kuperus et al., 2026) but has not yet been fully validated to demonstrate restoration of functional motor output in injured rats. Addressing these questions in future studies is essential to optimize MC-RPNI-driven exoskeleton control and to enable reliable, long-term restoration of motor function.

## 5. Conclusion

The MC-RPNI represents a promising biological peripheral nerve interface for restoring motor function in individuals with motor impairments through exoskeleton control. Previous MC-RPNI studies in the rodent model identified 3 months post-surgery as an effective assessment window for construct maturation and biological amplification, with the MC-RPNI shown to effectively amplify small peripheral nerve signals that convey motor commands *in situ*. In this study, robust histological and electrophysiological evidence demonstrate that the MC-RPNI remains structurally intact and functionally viable 12 months postoperatively as a biological amplifier. This substantial extension in demonstrated longevity—through muscle regeneration, reinnervation, and revascularization—indicates that the MC-RPNI can function as a durable, long-lasting neural interface. These findings support the translational potential of the MC-RPNI for long-term exoskeleton control applications. Future preclinical studies should focus on physiologic signaling of the MC-RPNI in volitionally moving rats and should optimize both hardware and signal processing algorithms to accurately extract volitional motor signals from the MC-RPNI construct *in vivo*. These advances will further facilitate precise and intuitive exoskeleton control that aligns with user intent and provide a long-term solution for individuals with motor impairments to regain lost motor function.

## Declarations

### Ethics approval and consent to participate

All animal care and surgical procedures were approved by and conducted in compliance with the University of Michigan Institutional Animal Care and Use Committee (IACUC) guidelines.

### Consent for publication

All authors have approved this manuscript for publication. It has not been previously published, nor is it currently under consideration for publication elsewhere.

### Availability of data and materials

The authors declare that the data and supporting materials used in the publication of this manuscript are readily available for the reader upon request.

### Authors’ contributions

Conceptualization: Y.T., R.B.G., P.S.C., and S.W.P.K.; Investigation: Y.T., A.R., C-H.L., M.J.W., W.A., K.L.B., and R.K.; Analysis: Y.T.; Funding acquisition: R.B.G., P.S.C., and S.W.P.K.; Project supervision: A.K.S-W., R.B.G., P.S.C., and S.W.P.K.; All authors contributed to writing, review, and editing.

## Acknowledgments

We thank Jana Moon for technical assistance. Figures were created in part with BioRender.com.

